# Advancing Cyanobacterial Toxin Monitoring Capacity: A Large-Scale Multi-Year Comparison of ELISA, LC-MS/MS, and qPCR in Temperate Waters

**DOI:** 10.64898/2026.11.26.769442

**Authors:** Malin Olofsson, Ana Cekol, Sofia Persson, Anabella Aguilera, Lauren Davies, Bengt Karlson, Aida Zuberovic Muratovic

## Abstract

Cyanobacterial toxins are an increasing environmental and public health concern, driven by rising temperatures and anthropogenic pressures such as eutrophication. Due to the colder climate, Northern Europe is generally believed to be less vulnerable, however, cyanobacterial blooms have increased in recent years in many areas including Arctic lakes and Northern Baltic Sea. Yet, monitoring remains challenging due to toxin diversity, variable bloom dynamics, and the differences in analytical targets among methods. We compared the complementarity, agreement, and practical utility of enzyme-linked immunosorbent assay (ELISA), liquid chromatography tandem mass spectrometry (LC-MS/MS), and quantitative polymerase chain reaction (qPCR) for detecting cyanobacterial toxins and toxin-producing genotypes. This large-scale, multi-season study leveraged a sampling effort encompassing over 816 samples from freshwater, brackish, and marine ecosystems across Sweden over three consecutive summers. Toxins detected included microcystins, nodularin, cylindrospermopsins, anatoxins, and saxitoxins; where the fraction found in the cyanobacteria or as dissolved toxins varied with toxin type. Overall, concentrations measured using the three methods were proportional, but ELISA yielded, on average, approximately three times higher values than LC-MS/MS. ELISA provided high-throughput with lower selectivity compared to LC-MS/MS that ensured congener specific confirmation while qPCR complementarily revealed widespread presence of toxin-gene-carrying cyanobacteria. Across the 173 triple-analyzed samples, the combined use of ELISA, LC-MS/MS, and qPCR improved interpretation of cyanotoxin occurrence, bloom stage and potential risk compared to any single method alone. This multi-season field study represents one of the most extensive evaluations of these methods applied for cyanobacteria and their toxins in temperate waters.

## 1. Introduction

Cyanobacterial blooms are a recurrent feature of temperate aquatic ecosystems and pose risks to environmental and public health due to their capacity to produce potent toxins, including microcystins, nodularin, anatoxins, cylindrospermopsin, and saxitoxins. While Northern Europe has traditionally been considered less affected by cyanobacterial blooms, recent evidence indicates increasing occurrences in both Arctic lakes (Lau and Goedkoop 2025) and the northern Baltic Sea (Olofsson et al. 2020). Toxins produced during such blooms can accumulate in aquatic food webs and compromise the safety of recreational and drinking water resources (Kankaanpaa et al. 2022; Karjalainen et al. 2008). In the Baltic Sea, favorable brackish conditions, extensive stratification, and nutrient enrichment promote large-scale summer blooms in which toxin-producing cyanobacteria, such as *Nodularia spumigena*, occur regularly and may reach high biomass levels (Kahru and Elmgren, 2014). Similar concerns exist in regional freshwater lakes, where blooms are commonly dominated by *Dolichospermum* spp., *Microcystis* spp., and *Aphanizomenon* spp. (Dirks et al. 2023). While *Nodularia* spp. is mainly associated with the Baltic Sea, where nodularin has been reported in bivalve shellfish (Olofsson et al. 2025), nodularin has also been detected in bivalves collected along the Swedish west coast (España-Amortegui et al. 2023).

Despite the ecological and societal relevance of cyanotoxins, their monitoring remains challenging. Cyanobacterial blooms are highly heterogeneous in space and time (Rolff et al. 2007), many toxins occur in both intracellular and extracellular forms (U.S. Environmental Protection Agency 2014), and numerous toxin congeners and toxin-producing genotypes may coexist within natural communities (Bouaïcha et al. 2019; Johansson et al. 2026). Consequently, reliable monitoring often requires analytical approaches that target different biological and chemical components of cyanobacterial populations. A range of analytical methods is available for detecting cyanobacterial toxins and toxin-producing organisms. Enzyme-linked immunosorbent assay (ELISA) is widely used because of its operational simplicity, relatively low cost, and high-throughput capacity. Commercial ELISA assays for microcystins and nodularin rely on antibodies targeting the ADDA moiety, enabling broad detection across congeners; however, cross-reactivity, matrix effects, and the lack of congener-specific information may complicate interpretation. In contrast, liquid chromatography coupled with tandem mass spectrometry (LC-MS/MS) enables highly sensitive and selective identification and quantification of individual toxins (Pekar et al. 2016; España Amórtegui et al. 2023), which is particularly advantageous for the analysis of chemically diverse microcystin congeners. However, LC-MS/MS often requires specialized instrumentation, extensive sample preparation, and analytical standards that may not be commercially available for all toxin variants. Quantitative PCR (qPCR) targets the genetic potential for toxin production by quantifying biosynthesis genes, including *mcyE/ndaF* (microcystins and nodularins), *cyrA* (cylindrospermopsin), and *sxtA* (saxitoxins), which can be analyzed simultaneously in multiplex assays (Al-Tebrineh et al. 2012). Because qPCR can detect toxigenic cyanobacteria even when toxin concentrations are low, it provides a valuable early-warning tool and ecological indicator (e.g., John et al. 2026). Nevertheless, gene abundance does not necessarily correspond to toxin concentration because of variation in gene copy number, strain composition, physiological regulation, and the presence of PCR inhibitors in environmental samples.

In Sweden, there is currently no comprehensive national monitoring programme that routinely measures cyanotoxins across all aquatic environments. Instead, monitoring is based largely on collaborations among local authorities, governmental agencies, and research organizations. Routine monitoring of bivalve mollusks includes analysis of cyanobacterial toxins to ensure seafood safety, while implementation of the Drinking Water Directive (EU) 2020/2184 requires drinking water producers to monitor microcystin-LR when cyanobacterial blooms may occur in source waters. As cyanobacterial blooms and associated health concerns gain increasing attention, there is a need to evaluate monitoring approaches that combine early detection capability with reliable toxin identification and quantification.

Despite the widespread application of ELISA, LC-MS/MS, and qPCR, studies directly comparing all three methods in natural monitoring programmes remain scarce. Most previous studies have focused on pairwise comparisons, particularly between ELISA and LC-MS/MS, or have examined qPCR alongside toxin measurements under laboratory conditions or with limited field replication (Madany et al. 2025; Schürmann et al. 2024). Studies from European lakes and rivers have reported good agreement between qPCR and LC-MS/MS measurements of microcystins (Jablonska et al. 2024; Schürmann et al. 2024), yet comparable assessments in brackish environments are largely lacking. Furthermore, comprehensive multi-season datasets spanning freshwater lakes, brackish Baltic Sea waters, and fully marine coastal environments are rare. Consequently, there remains limited empirical evidence on how these methods perform across contrasting environmental conditions, how frequently they agree or diverge in detection outcomes, and how their combined use may strengthen cyanotoxin monitoring and management.

To address these gaps, we analyzed a large multi-season dataset comprising biomass and water samples collected from freshwater, brackish, and marine environments across Sweden. A substantial proportion of samples were analyzed by multiple methods, including a unique subset examined using ELISA, LC-MS/MS, and qPCR simultaneously. The objectives were to (i) quantify concordance and divergence among methods, (ii) identify method-specific strengths, limitations, and sources of bias across environmental contexts, and (iii) evaluate the extent to which the methods provide complementary information for detecting cyanotoxins and toxin-producing cyanobacteria. Ultimately, we assess how integrated analytical strategies can strengthen cyanotoxin monitoring and support management decisions in temperate aquatic ecosystems.

## 2. Methods

### 2.1 Sample collection

The sampling campaign was designed based on ongoing activities and monitoring efforts during the years 2022-2025 (Fig. 1). Water samples were collected primarily during the summer months from multiple monitoring programs across Sweden, including inland waters (e.g., Lake Mälaren, Stockholm region) conducted by the Swedish University of Agricultural Sciences (SLU), lakes monitored by local municipalities for recreational water quality, offshore sites in the Baltic Sea monitored by the Swedish Meteorological and Hydrological Institute (SMHI), the Gulf of Bothnia monitored by Umeå Marine Science Center (UMF), marine environments along the Swedish west coast monitored by the Swedish Food Agency, as well as selected bathing waters on Gotland island and two drinking water treatment facilities. In total, 816 samples were obtained from 189 different sites in inland, brackish, and marine environments, of which 446 originated from brackish waters, 295 from freshwater systems, and 74 from marine environments (Fig. 1). Many sites were sampled only once or twice, but 19 of them were sampled at least ten times, and the site with the maximum number of samples was sampled 39 times.

**Fig. 1.**
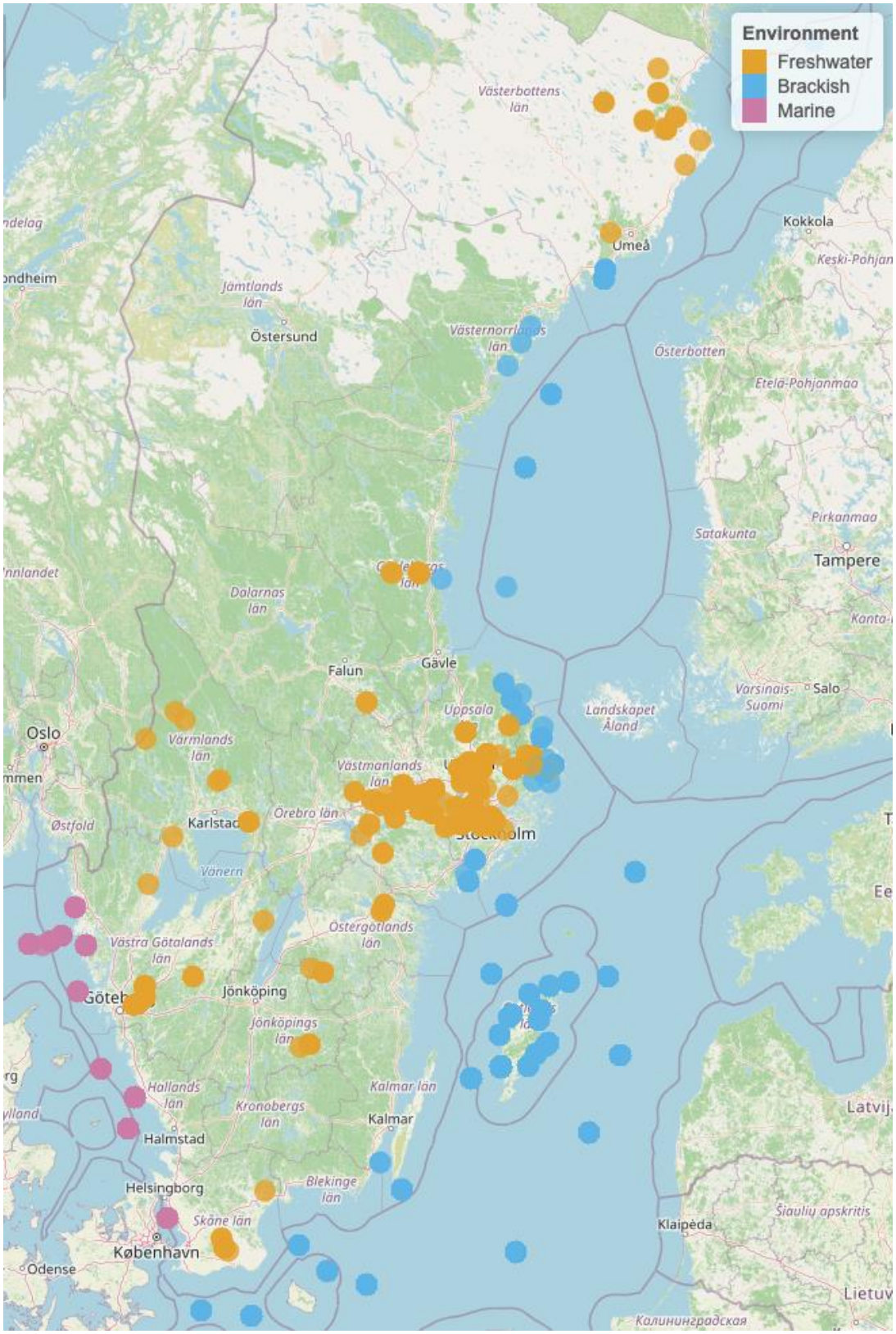
Map of the sampling locations of the 816 water samples categorized as brackish (blue), freshwater (orange), and marine (pink). Map created using leaflet in R.

The applied analytical approaches included toxin quantification by enzyme-linked immunosorbent assay (ELISA) and liquid chromatography coupled to tandem mass spectrometry (LC–MS/MS), as well as quantitative polymerase chain reaction (qPCR) for the detection of toxin-biosynthesis genes. The majority of samples were analyzed using ELISA (n = 805), followed by qPCR (n = 441) and LC–MS/MS (n = 219). Overlap between methods varied, with subsets of samples analyzed by two or all three approaches, ELISA and qPCR (n=441), ELISA and LC-MS (n=215), qPCR and LC-MS/MS (n=173), all three methods (n=173). Given the wide range of available extraction protocols for microcystins, several approaches were evaluated, and a method providing both high efficiency and practical applicability was selected for subsequent analyzes.

### 2.2 Enzyme linked immunosorbent assay (ELISA)

To determine the toxin concentration in the water and biomass, samples were collected by filtration of 10 to 1000 mL of water, depending on density, onto 47 mm glass fiber (GF/C) filters with a pore size of 1.2 µm, and stored in cryo vials at -80°C until analysis. The filtered water was collected in PETG bottles or glass vials, and frozen at -20°C. Prior to analysis, extraction efficiency was evaluated by comparing three lysis approaches: heat treatment, the Abraxis lysis kit, and a combination of the Abraxis lysis kit and the heat treatment. As all methods gave comparable results, heat treatment alone was selected for the subsequent extractions. The GFC filters for biomass analysis were thawed at room temperature and then cut into two pieces using clean tweezers. One at a time, each half was placed into a glass tube and rinsed with 1 mL Milli-Q® water to detach the material from the filter. After placing both filter halves into the tube, an additional 1 mL of Milli-Q® was added to wash the sides of the tube and submerge the filter at the bottom. For filters with lots of biomass, more than 3 mL of water was added. Tubes were placed in a water bath at 80°C for 10 min, based on Metcalf and Codd (2000). Filters were removed and squeezed from liquid with clean tweezers. Two mL of liquid was filtered through a 0.22 µm PVDF filter to a 2 mL glass vial. The extract was stored at -20°C until ELISA analysis (Chorus and Welker 2021a).

The extracts were analyzed using the Abraxis Microcystins-ADDA SAES ELISA kits to quantify total microcystins and nodularin content (depicted as MC/NOD). 50 µl of each standard and sample was loaded in duplicates onto the plate, the antibody solution was added and the plate was incubated for 90 min. Following three washes with the provided washing buffer, the enzyme conjugate solution was added to the plate, which was then incubated for 30 min. The plate was then washed three additional times, before the color solution was added and incubated for a further 30 min, after which the stop solution was added. Absorbance was measured using a Hidex Sense plate reader. A multichannel pipette was used for addition of each of the reagents. When the toxin concentration exceeded the upper limit of the assay (> 5 µg L^-1^), the samples were diluted with Milli-Q® water and re-analyzed.

Abraxis ELISA kits manufactured by Gold Standard Diagnostics were also used to analyze cylindrospermopsin (CYN) in certain samples. The procedure was similar to ADDA ELISA, except that the enzyme conjugate solution was added just before the antibody solution and a shorter incubation time was applied (45 min). The plate was washed four times before addition of the color solution, following 45 min of incubation and addition of stop solution.

Following the manufacturer’s instructions, the limit of detection (LOD) for both CYN and MC/NOD kits is 0.05 µg L^-1^, and all samples with concentrations below this value were set to 0. However, in biomass (intracellular-toxin) samples extracted from filters, final concentrations ranged lower than 0.05 µg L^-1^ due to the concentration factor dependent on the water volume filtered. For example, if sampling 300 mL on a filter, and then rinsing the material in 3 mL during extraction we can detect concentrations 100 times below the LOD. In the case of regular water samples (extracellular-toxin), concentrations can not go below the LOD. The in situ toxin concentration was calculated via a concentration factor (water volume filtered divided by water added during extraction), followed by taking the ELISA raw value divided by concentration factor multiplied by the dilution factor. In terms of toxin monitoring, it’s also important to know what proportion of toxins are captured by the methods used and here is also the ratio between toxins found intracellularly vs extracellularly important. Using the ELISA method this was examined.

### 2.3 Liquid chromatography tandem mass spectrometry (LC-MS/MS)

To determine the toxin concentration in the water, samples were collected by filtering 10 to 1000 mL of water, depending on cell density, onto 47 mm 2 µM pore size polycarbonate (PC) filters. The filters with the bloom-biomass were stored in cryovials at −80 °C until analysis. For a selective and specific analysis of different cyanotoxin congeners in the water samples a multi-toxin quantitative approach with UPLC-MS/MS was used based on in-house validated methods previously published by (España Amórtegui et al., 2023) and (Pekar et al., 2016). Toxins quantities in situ were determined based on volumes passed through the PC filters. Cryo tubes containing the still wet biomass adsorbed to PC filters were freeze-thawed in 3 cycles at −80 °C for 20 minutes per cycle and thawed in a water bath at ambient temperature. While holding the folded filter with tweezers right above the cryo tube each filter was cut 3 times, using filter-dedicated scissors to avoid cross-contamination, starting from the filter-edge upwards resulting in totally 4 pieces of filter in each cryo tube. To each of the tubes 1.5 mL of deionized water was added whereafter tubes were vortexed for 1 minute and shaked for 30 minutes for optimal release of intracellular cyanotoxins. The sample tubes were then centrifuged at 8000 × *g* for 3 minutes and the supernatant was aspirated using 1 mL-syringe and filtered through a 0.22 µm PVDF filter into LC-vials. 100 µL of each sample extract was injected in the UPLC-MS/MS system and quantification of 17 cyanotoxins from different classes (including anatoxins, cylindrospermopsins, nodularin and microcystins) was performed in dynamic multiple reaction monitoring (MRM) mode using a triple quadrupole mass spectrometer, Xevo TQ-S from Waters (Manchester, United Kingdom). The limit of quantification (LOQ) of the method was 0.1 µg L^-1^. Some toxin concentrations were included in the dataset despite being below the validated LOQ of the method. Such values were retained only when the analyte was unequivocally identified and produced a robust signal well above the signal-to-noise level (S/N > 10), supporting reliable estimation of its concentration. To be able to compare with ELISA results were presented as total concentration of microcystins and nodularin and depicted as MC/NOD.

### 2.4 DNA extraction and quantitative PCR analysis of cyanobacteria and toxin genes

To determine total cyanobacteria and toxin gene abundance in water samples, 0.01 to 1 L of water were filtered onto 47 mm 2 µM pore size PC filters. Filters were placed in cryovials and stored at −80°C until analysis. DNA extractions and qPCR analyze were conducted as described in the Phytoxigene™ CyanoDTec kit protocol (Diagnostic Technology). In summary, the filters were placed face-down into bead-beating tubes (BioGX bead lysis tubes) containing a lysate buffer. The tubes were then placed in a bead beater (Fisherbrand Bead Mill 24) at the highest setting for 2 min, followed by centrifugation at 14,000 rpm for 1 min. The recovered supernatant varied in volume from 50-450 µl, and was stored at −80°C until qPCR analysis.

Total cyanobacteria were identified and quantified using a qPCR assay targeting the cyanobacterial 16S rRNA gene with the Phytoxigene™ CyanoDTec Total Kit (Diagnostic Technology, cat. no. 205-0050), which also contained an internal amplification control (IAC) to monitor qPCR inhibition. The toxin biosynthesis genes *cyrA* (cylindrospermopsin), *mcyE/ndaF* (microcystin/nodularin), and *sxtA* (saxitoxin) were detected and quantified in triplex format using the Phytoxigene™ CyanoDTec Toxin Gene Kit (Diagnostic Technology, cat. no. 205-0051). All qPCR reactions were performed on a CFX96 real-time PCR system (Bio-Rad) using 5 µL of DNA template in a total reaction volume of 25 µL (20 µL mastermix). Thermal cycling conditions followed the manufacturer’s protocol for the Phytoxigene™ CyanoDTec kits (Diagnostic Technology). All samples were run as single reactions as per manufacturer’s instructions. Each plate contained a no-template control (NTCs), consisting of 5 µl nuclease-free water. Amplification data were analyzed using CFX Maestro Software v2.3 (Bio-Rad), and cycle of quantification (Cq) values were determined using the regression method implemented in the software. Quantification was performed using the standards supplied with the Phytoxigene™ CyanoDTec kits according to the manufacturer’s instructions. The concentration per reaction was converted to concentration per L of the original water sample using the following formula:

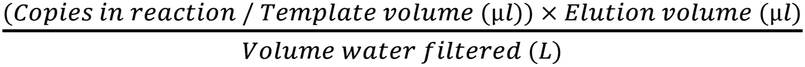

Inhibition in qPCR was monitored for each sample using the IAC. In line with the kit manufacturer’s instructions, a sample was considered invalid if the Cq value of the IAC was more than 1.5 cycles higher than that of the NTC sample, and it was re-run diluted in 1:10, 1:50, or 1:100 ratio with nuclease-free water. Relative toxicity was explored by dividing the concentration of each of the toxin genes with the total cyanobacterial abundance estimated using the 16S rRNA gene.

### 2.5 Determination of limit of detection and limit of quantification of the mcyE/ndaF, cyrA, and sxtA qPCR assay

The LOD and LOQ for the *mcyE/ndaF*, *cyrA*, and *sxtA* triplex assay were determined using a two-fold serial dilution of the DNA quantification standards supplied with the kit. Twelve dilution levels were analyzed, each in five replicate wells, starting from a nominal concentration of 1000 copies per reaction. The LOD95% were estimated by fitting logistic regression models to each target separately, as described by Persson et al. (2021). Detection status was used as a binary response variable, and the log_2_-transformed nominal concentration served as the explanatory variable. LOD95% values were calculated by solving the model equation for *P* = 0.95.

The LOQ was established based on three criteria, modified and adapted from the European Union Reference Laboratory for foodborne viruses (2025) and Lowther et al. 2019. First, it could not be lower than the LOD95%. Second, the LOQ was required to fall within the linear range of the assay, defined as the lowest concentration at which a consistent linear response was observed, as determined by visual inspection. Third, quantification precision was assessed using the coefficient of variation (CV) of the estimated concentrations, which was required to remain below 35% (Foorotan et al. 2017). Concentrations (gene copies per reaction) were derived from qPCR results using the respective standard curve for each target. Measured concentrations of water samples falling below LOD95% were set to LOD95%/2 (as long as detected), and values falling between LOD95% and LOQ were set to (LOD95% + LOQ) / 2.

### 2.6. Qualitative relationship between ELISA, LC-MS/MS and qPCR

To explore the sensitivity of the different methods we created contingency tables for pair-wise comparisons using Cohen’s kappa coefficient test in R.

### 2.7 Quantitative relationship between ELISA, LC-MS/MS, and qPCR measurements

For microcystin and nodularin, where many samples were positive across a concentration range spanning several orders of magnitude, the quantitative relationship between the three methods (ELISA, LC-MS/MS, and qPCR) was investigated using linear mixed-effects models. One model was fitted for each pair of methods, and only samples with concentrations above the LOQ for both methods were included. Two samples analyzed with qPCR were removed from the quantitative comparison due to inconsequent results in Cq values between runs.

For ELISA, the MC/NOD concentration (µg L⁻¹), was used, as the assay does not distinguish between congeners. For LC-MS/MS, the concentrations of the individual microcystin congeners and nodularin were summed (MC/NOD; µg L⁻¹). For qPCR, the combined copy number of the toxin synthesis genes *mcyE*/*ndaF* (gene copies L⁻¹), was used. All values were log_10_-transformed prior to analysis, as on the log scale the residual variance is approximately constant and the relationship between methods is expected to be linear.

Three models were fitted: LC-MS/MS as a function of ELISA, LC-MS/MS as a function of qPCR, and ELISA as a function of qPCR. As many sites were sampled repeatedly, sampling sites were included as a random effect, with the intercept allowed to vary between sites. This accounts for the fact that samples from the same site can be expected to be more similar to each other than samples from different sites, and thereby meets the assumption of independent residuals.

The models were fitted using the lmer function of the lme4 package (Bates et al., 2015) in R (R Core team 2025). Residuals were plotted and visually inspected to confirm homoscedasticity and normality. 95 % prediction intervals (PIs) for future samples from sites not included in the data set were constructed using the predictInterval function of the merTools package (Knowles and Frederick, 2026; Gelman and Hill, 2007; Bates et al., 2015), based on 50 000 simulations. The intervals reflect three sources of variation: the residual variation (i.e., the variation between individual observations), the uncertainty in the fixed-effect estimates (the slope and the overall intercept), and the between-site variation in intercepts, where an unknown site was assigned an intercept drawn at random from the estimated distribution of station intercepts (using the option new.levels = “draw”).

For cylindrospermopsin, where substantially fewer samples tested positive and the concentration range was narrower, the relationships were instead described using simple linear regression (lm function in R) for each pair of methods, again restricted to samples above the LOQ for both methods and using log_10_-transformed values.

### 2.8 Quantitative agreement between ELISA and LC-MS/MS measurements

For MC/NOD, the quantitative agreement between ELISA and LC-MS/MS, which both report concentrations in the same unit (µg L⁻¹), was additionally evaluated using Bland-Altman analysis (Bland and Altman 1986), again restricted to samples above the LOQ for both methods. For each sample, the difference between the log_10_-transformed ELISA and LC-MS/MS concentrations was calculated and plotted against the mean of the two log₁₀ concentrations. The mean difference (bias) and the 95 % limits of agreement (mean difference ± 1.96 SD) were then calculated. As the differences were computed on the log scale, the back-transformed bias and limits of agreement correspond to the ratio of ELISA to LC-MS/MS concentrations. These results were therefore expressed as fold differences between the methods to facilitate the interpretation. No corresponding analysis was performed for CYN, due to the small number of positive samples for both methods.

## 3. Results

### 3.1 Overview of sampling campaign

In total 816 samples from 189 unique locations were obtained across inland Sweden and the Baltic Sea, and the west coast of Sweden, where 446 were from brackish, 295 from freshwater, and 74 from marine environments (Fig. 1). The majority of the samples were analyzed with ELISA, approximately half with qPCR, and 230 samples were analyzed with LC-MS/MS.

### 3.2 Toxin analysis by ELISA

A total of 805 individual samples were analyzed with ELISA to measure MC/NOD concentration, where samples from freshwater in general contained higher toxin values as compared to those in estuarine and marine environments (Fig. 2A). The biomass portion of the toxin was measured in 802 samples and the extracellular portion in 681 of the samples; and more commonly detected in the biomass portion, where only 65 (8.1%) samples fell below LOD, while among the extracellular portion this number was 343 (50.3%). The percent of toxin found in biomass, relative to that detected outside the cells, was 48% in brackish samples, 63% in freshwater samples, and 4% in marine samples (Fig. 2C). However, the number of marine samples was limited, and the measured percentages were generally very low. Substantial variation was observed between samples, with the lowest and highest percentages in both environments approaching 0% and 100%, respectively. This indicates that, in some samples, the toxin was detected almost exclusively outside the cells, whereas in others it was detected almost exclusively in association with the biomass. These differences may reflect variation in bloom stage, or in the species composition in the samples.

**Fig. 2.**
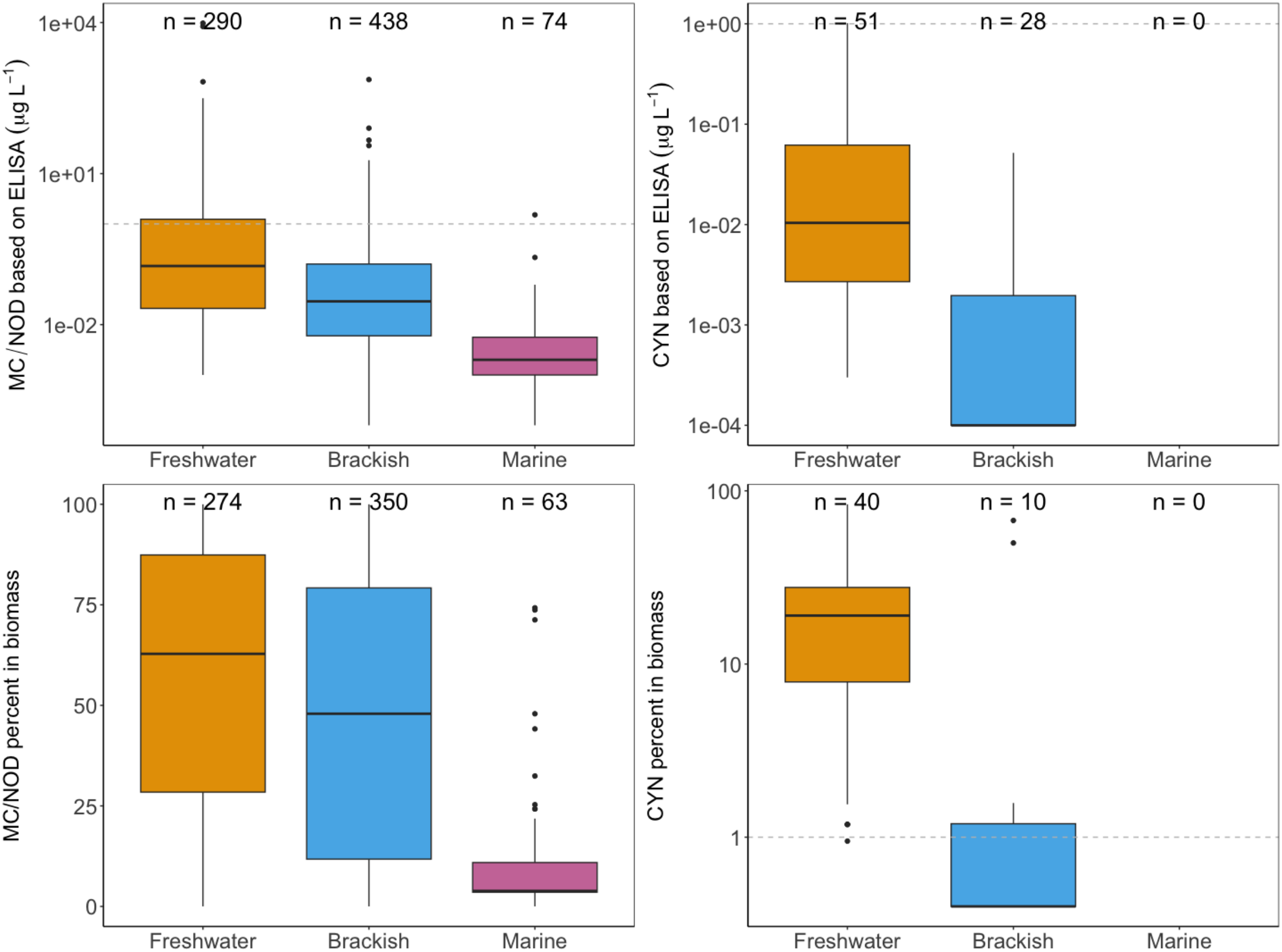
A) Microcystin/nodularin (MC/NOD) concentration based on ELISA measurements in cellular biomass. B) Cylindrospermopsin (CYN) concentration based on ELISA in biomass. The dashed lines indicate drinking water recommended limits of 1 µg L^-1^. Based on ELISA measurements we determined the percent of C) microcystin/nodularin (MC/NOD) and D) cylindrospermopsin (CYN) quantified in biomass in contrast to dissolved in the water.

ELISA was also used to measure CYN concentration in 80 samples, with similarly highest concentrations in freshwater samples (Fig. 2B). The biomass portion was measured in 80 samples and the extracellular toxin portion in 54 of these. The concentration was below LOD in 30 (37.5%) of the biomass samples, and in 25 (46.3%) of the extracellular samples. For CYN detected in cells as compared to as dissolved, the median value was 0.40% (n = 10) for brackish and 19% in freshwater (n = 40), but similarly for MC/NOD were the lower percentage based on very low average concentrations in the brackish samples (Fig. 2D).

### 3.3 Toxin analysis with LC-MS/MS

In 23 of the 230 samples analyzed with LC-MS/MS neither of the 17 cyanotoxins were detected, whereas at least one toxin was present at concentrations above the LOQ of the method in all remaining samples. In toxin-positive samples, either nodularin (NOD) occurred as the sole detected toxin or at least two other toxins were present, most often in the absence of NOD. NOD was also detected at the highest concentrations observed in the study and exclusively dominating in samples originating from the Baltic Sea (brackish and marine waters). The toxin detected at the second-highest concentrations after NOD was MC-RR, which, together with MC-LR, was also among the most frequently occurring toxins in freshwater samples. Other cyanotoxins frequently detected by LC–MS/MS included MC-RR [D-Asp3], MC-LR [D-Asp3] detected in pair with MC-RR [D-Asp3, (E)-Dhb7], as well as MC-YR, MC-LR [Dha7], and MC-WR. In fewer than 20 samples MC-HilR, MC-LY, MC-LF, and MC-HTyR were detected, whereas MC-LA was not detected in any of the analyzed samples. In some samples, toxin signals were observed below the LOQ of the method but above 1/2 of the LOQ. If all the analytical identification criteria were fulfilled, these values were considered relevant for inclusion in the dataset as they were allowing reliable estimation of toxin concentrations. Specifically, this decision was based on the signal-to-noise ratios that were much higher than 10 (S/N >10) for both the quantifier (Qv) and qualifier (Qu) transitions, and their Qv/Qu ratios corresponded to those observed for the respective toxins in calibration standards. Among the hydrophilic toxins comprised by the method, anatoxin-a (Ana-a) was not detected in any sample, whereas cylindrospermopsin (CYN) was detected in 24 samples (four of which were > ½ LOQ) and homoanatoxin-a (h-Ana) in seven samples (two of which were > ½ LOQ). Up to 12 toxins were detected simultaneously in a single freshwater sample (excluding NOD), although the most common number of toxins detected per freshwater sample ranged from two to six. When co-occurrence was observed, MC-LR was the toxin most commonly detected alongside NOD, and less frequently followed by MC-LR [D-Asp3] and MC-RR. For data comparison between the methods the concentrations of the various congeners of MC and NOD acquired with LC-MS/MS were combined to express as MC/NOD.

### 3.5 qPCR analysis of cyanobacteria and toxin genes

The analytical performance of the commercial *cyrA, mcyE/ndaF*, and *sxtA* triplex qPCR assay was first verified by determining the LOD95% and the LOQ. The LOD95% was 4.4 gene copies per PCR reaction for all three targets (Fig. 3, top). The LOQ was at 31.25, 7.8, and 7.8 gene copies per reaction for *mcyE/ndaF, cyrA* and *sxtA*, respectively. All three targets showed linear amplification across the dilution series, giving a broad quantitative dynamic range (Fig. 3, bottom).

**Fig. 3.**
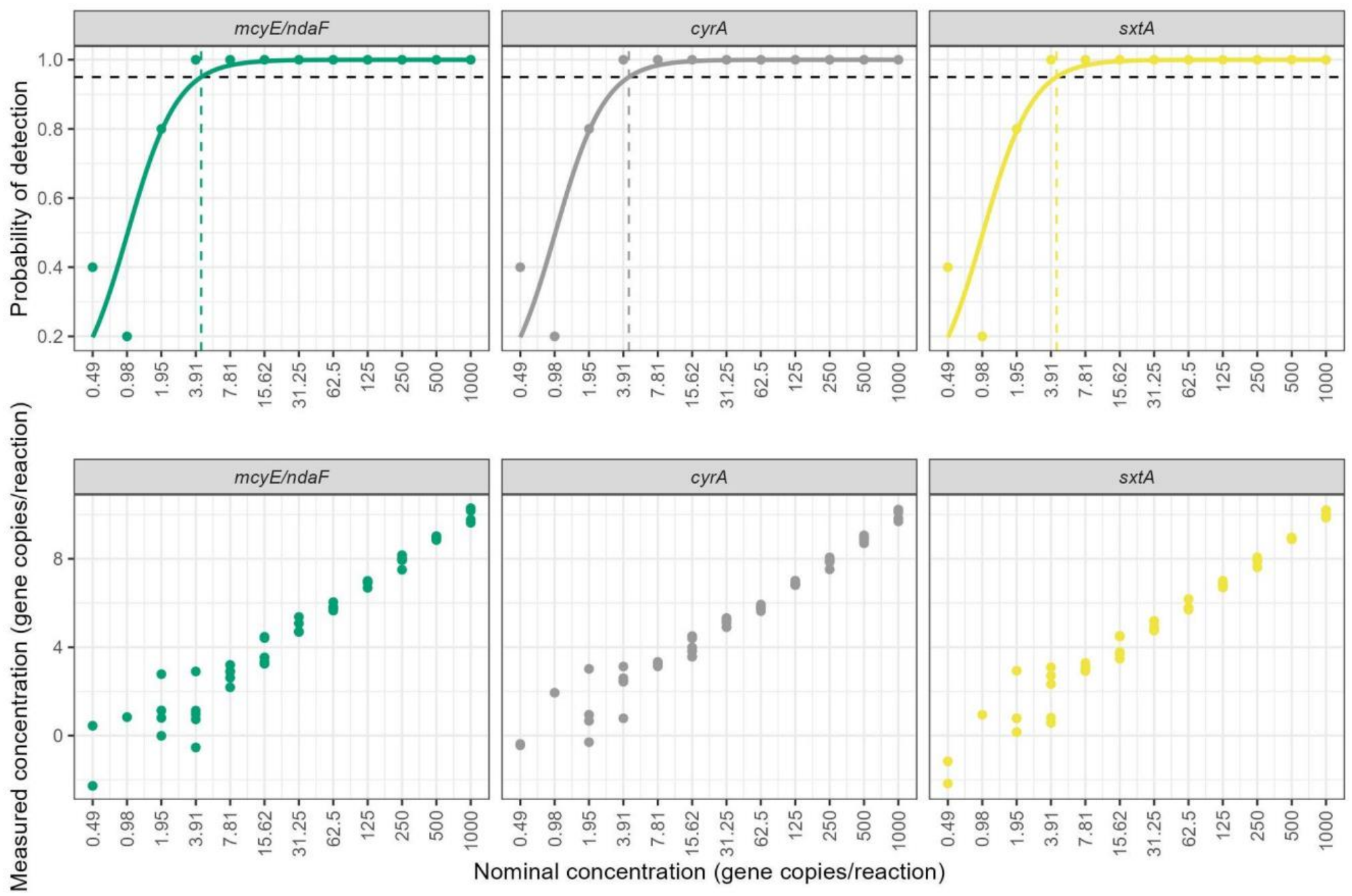
Top: Probability of detection for cyanobacterial toxin genes across a dilution series. Dots represent observed proportions of positive qPCR detections, and solid lines represent the predicted probability of detection. Dashed vertical lines indicate the LOD95%. Bottom: Relationship between nominal and detected concentrations. Dots represent the detected concentrations for each nominal concentration in the qPCR dilution series.

The volumes that were analyzed fell within the range of 0.01–1 L. The sample-level LOD95% and LOQ thus depend on the volume of water filtered. Only 5 µL of the 100 µL nucleic acid eluate is used as template in each qPCR reaction, which represents one-twentieth of the extracted sample volume that was used for each reaction. Taking this ratio and the filtered volume into account, the LOD95% corresponds to 8,800–88 gene copies L^-1^. The LOQ corresponds to 62,500–625 (*mcyE/ndaF*) and 15,600–156 (*cyrA* and *sxtA)*) gene copies L^-1^ for 0.01–1 L of filtered water.

A total of 441 samples was analyzed with qPCR with the cyanobacterial 16S rRNA gene detected in all except one brackish water sample. Among the three toxin genes, 90% of the samples showed detection of the *mcyE/ndaF* (n = 394), 30% of *sxtA* (n = 131), and 30% of *cyrA* (n = 130) in both lake and Baltic Sea samples. There was a lot of overlap between *mcyE/ndaF* and both *sxtA* (n = 121) and *cyrA* (n = 123) (Fig. 4). In lake samples were only seven samples containing *sxtA* genes without any of *cyrA* and *mcyE/ndaF* while *cyrA* was always with the other two, and in the Baltic Sea only 5 *cyrA* was without the other two and one *sxtA* containing sample without *mcyE/ndaF* and *cyrA* (Fig. 4). There were 31 samples where cyanobacterial 16S was detected but not any of the toxin genes, out of which 14 were from brackish water environments, 9 from marine and 8 from freshwater. However, 22 of these samples had detected MC/NOD with ELISA, with concentrations ranging from 0.001-25.4 µg L^-1^ in biomass samples. Relative toxicity was calculated for each gene type divided by cyanobacterial 16S gene abundance in the sample, where only a few had values above 1, the majority of samples were much lower (Fig. 4C). Besides being the most frequently found toxin gene, *mcyE/ndaF* was also the most abundant one across all three environments (Fig. 4D).

**Fig. 4.**
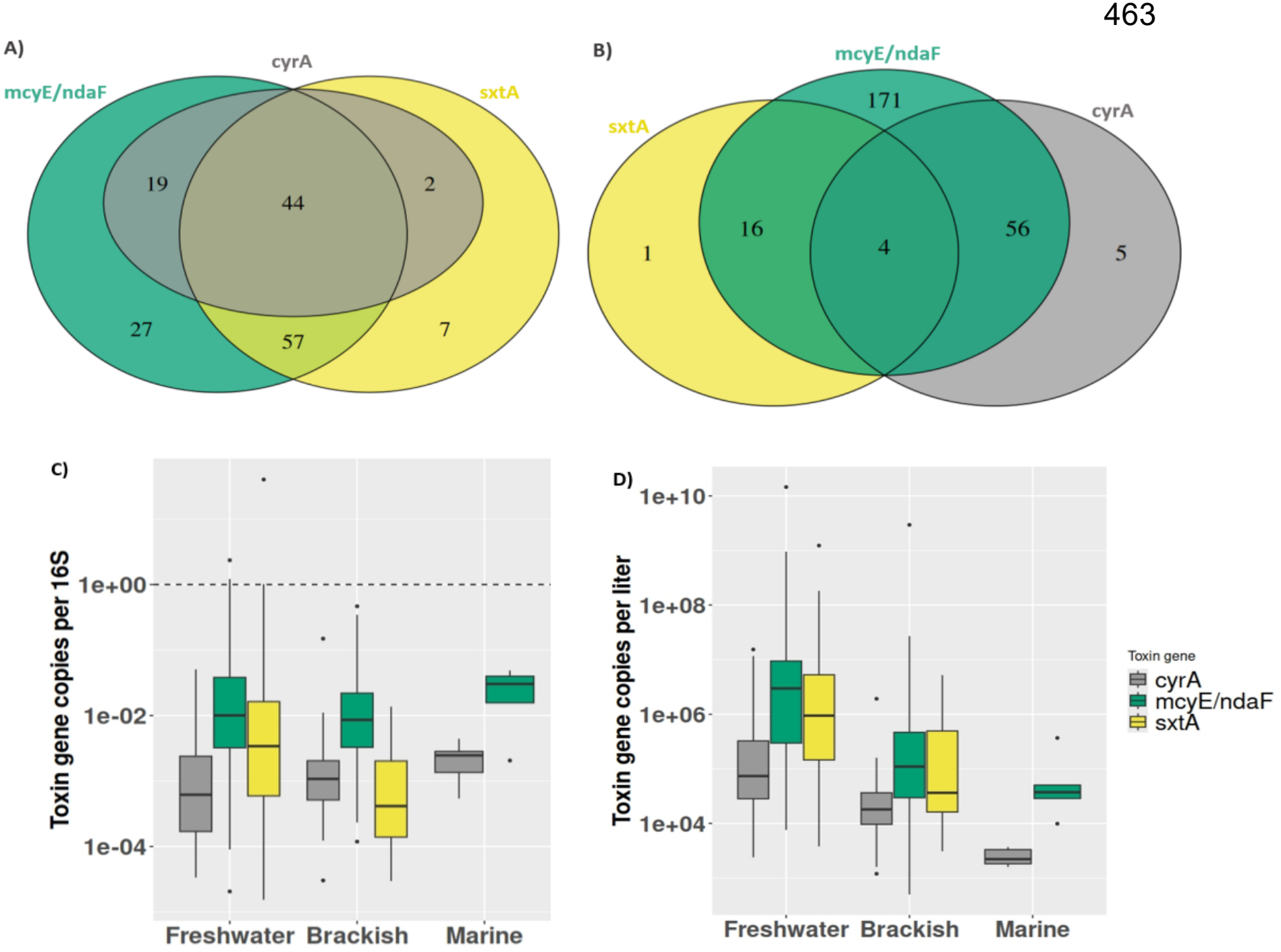
Venn diagram showing overlap of toxin gene presence detected with qPCR in A) lake samples (n = 157), and B) Baltic Sea samples (n = 253). Only included when >LOD. C) Relative toxicity (toxin gene per 16S genes) across environments. Dashed lines indicate a 1:1 ratio. Only included when >LOQ. D) Toxin gene copies per liter across environments. Only included when >LOQ.

### 3.6. Comparison between ELISA, LC-MS/MS and qPCR

The levels of agreement between the three methods were evaluated for detection of MC/NOD and CYN. For MC/NOD, ELISA and LC-MS/MS showed moderate agreement (κ =0.4824, 95% CI [0.279, 0.686], Table 1.A1). In 13 cases ELISA detected positives while they were not found for LC-MS/MS (median = 0.001 µg L^-1^, Q1 = 0.001, Q3 = 0.016), while LC-MS/MS detected 5 positive samples (median = 0.002 µg L^-1^, Q1 = 0.0003, Q3 = 0.02) that were undetected by ELISA (p = 0.096). Out of 440 samples that were analyzed for MC/NOD with both ELISA and qPCR, 381 (87%) were detected by both methods, and 12 (2.7%) were undetected by both (Table 1.A2), with the overall agreement being weak to moderate (κ = 0.285, 95% CI [0.137, 0.432]), reflecting the strongly unbalanced distribution of positive and negative samples. Among the discordant samples ELISA detected 34 positive samples (median = 0.03 µg L^-1^, Q1 = 0.004 µg L^-1^, Q3 = 0.219 µg L^-1^) that qPCR missed, while in the opposite case there were 13 samples (median = 15,900 gc L^-1^, Q1 = 7,300 gc L^-1^, Q3 = 34,500 gc L^-1^), indicating that the discordance was skewed towards ELISA-positive/qPCR-negative results (p = 0.003). The agreement in detection between LC-MS/MS and qPCR was also weak to moderate (κ = 0.269, 95% CI [0.023, 0.516]), although 152 (88%) of the samples were detected by both methods (Table 1.A3). There were 11 samples detected by qPCR but undetected by LCMS (median = 16,300 gc L^-1^, Q1 = 14,200 gc L^-1^, Q3 = 124,800 gc L^-1^), and 6 samples in the opposite case (median = 0.011 µg L^-1^, Q1 = 0.001, Q3 = 0.2051), however there was no significant bias towards either of the methods (p = 0.332).

**Table 1.** Contingency tables for **A)** MC/NOD and **B)** CYN concentration or target genes detected in biomass for ELISA and qPCR; ELISA and LC-MS/MS, and; qPCR and LC-MS/MS. Only when >LOD.

| **Microcystin/Nodularin** |  |  |  | **Cylindrospermopsin** |  |  |
|---|---|---|---|---|---|---|
| **A.1** | LCMS |  |  | **B.1** | LCMS |  |
| ELISA | Negative | Positive |  | ELISA | Negative | Positive |
| Negative | 10 | 5 |  | Negative | 10 | 3 |
| Positive | 13 | 186 |  | Positive | 10 | 16 |
| *κ = 0.4824, 95% CI [0.279, 0.686], p-discordant = 0.09625244* |  |  |  | *κ =0.339, 95% CI [0.064, 0.614], p-discordant = 0.09228516* |  |  |
| **A.2** | qPCR |  |  | **B.2** | qPCR |  |
| ELISA | Negative | Positive |  | ELISA | Negative | Positive |
| Negative | 12 | 13 |  | Negative | 2 | 28 |
| Positive | 34 | 381 |  | Positive | 1 | 48 |
| *κ =0.285, 95% CI [0.137, 0.432], p-discordant = 0.003087676* |  |  |  | *κ =0.056, 95% CI [-0.062, 0.174], p-discordant = 1.117587e-07* |  |  |
| **A.3** | LCMS |  |  | **B.3** | LCMS |  |
| qPCR | Negative | Positive |  | qPCR | Negative | Positive |
| Negative | 4 | 6 |  | Negative | 114 | 6 |
| Positive | 11 | 152 |  | Positive | 36 | 17 |
| *κ = 0.269, 95% CI [0.023, 0.516], p-discordant = 0.3323059* |  |  |  | *κ =0.322, 95% CI [0.174, 0.469], p-discordant = 2.828878e-06* |  |  |

For detection of CYN, ELISA and LC-MS/MS showed moderate agreement (κ =0.339, 95% CI [0.064, 0.614]), although only 39 samples were tested by both methods (Table 1B.1). ELISA and qPCR showed low agreement (κ =0.056, 95% CI [-0.062, 0.174], Table 1B.2). There were significantly more samples where the toxin gene was detected by qPCR but the toxin not by ELISA, than in the opposite case (p = 1.117e-07). Lastly, qPCR and LC-MS/MS showed moderate agreement as well (κ =0.322, 95% CI [0.174, 0.469]), 66% of the analyzed samples were undetected by both and 10% were detected by both methods (Table 1B.3). Even here the number of samples detected by qPCR but not LC-MS/MS was significantly higher than in the opposite case (p = 2.829e-06).

### 3.7 Quantitative relationship between ELISA, LC-MS/MS, and qPCR measurements

For MC/NOD, all three method pairs showed a strong, approximately linear relationship on the log_10_ scale (Fig. 5, top). A slope of 1 indicates proportionality between methods, such that a tenfold increase in one measurement corresponds to a tenfold increase in the other. This was observed for LC-MS/MS versus ELISA (slope 0.98, 95% CI 0.92–1.03) and LC-MS/MS versus qPCR (slope 0.94, 95% CI 0.86–1.01), for which the confidence intervals included 1. In contrast, the slope for ELISA versus qPCR was lower (0.90, 95% CI 0.84–0.95), indicating that a tenfold increase in *mcyE/ndaF* gene copies corresponded, on average, to a 7.9-fold (10^0.90^) increase in ELISA concentration.

**Fig. 5.**
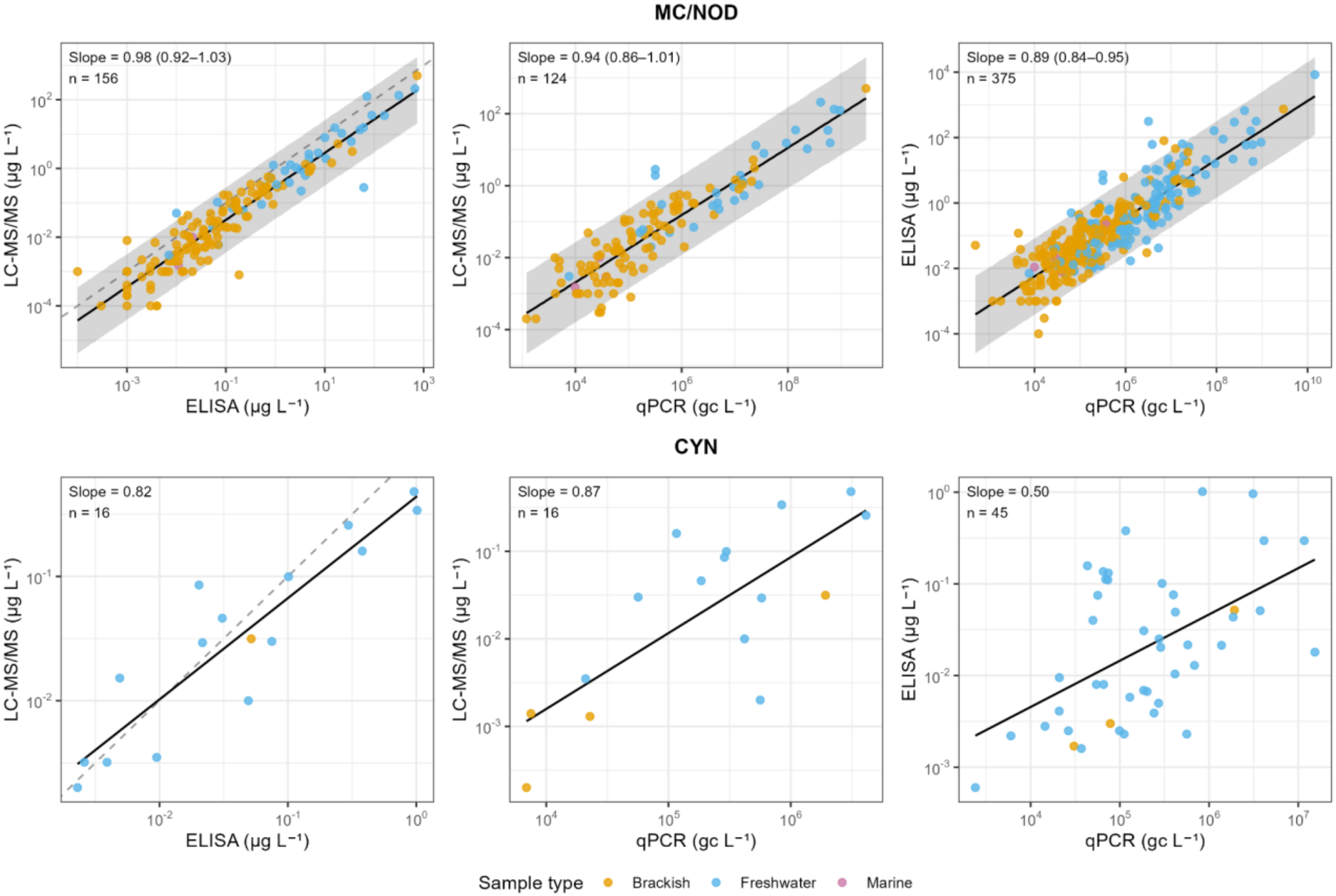
Pairwise comparison of LC-MS/MS, ELISA and qPCR for microcystin/nodularin (MC/NOD;top) and cylindrospermopsin (CYN; bottom), including only samples above the LOQ for both methods. Axes are on a log_10_ scale. Points are colored by sample type. For MC/NOD, the solid line shows the fixed-effect regression from a linear mixed-effects model with sampling station as a random intercept, and the shaded band the 95 % prediction interval for a new sample from an unknown station; the slope is given with its 95 % confidence interval in parentheses. For CYN, the solid line shows a simple linear regression. The number of samples (n) is given in each panel. The dashed line in the LC-MS/MS versus ELISA plots indicates the 1:1 relationship, i.e., where both methods report identical concentrations.

Although ELISA and LC-MS/MS measurements were proportional on average, ELISA systematically reported higher concentrations. Bland-Altman analysis showed that ELISA concentrations were, on average, 3.2-fold higher than those measured by LC-MS/MS (Fig. 6). However, the regression slopes from the linear model and systematic bias from the Bland-Altman analysis describe only the average relationship between the two methods and do not indicate how well a result from one method predicts the corresponding result from the other for an individual sample. This individual-sample agreement is reflected by the 95% PIs from the linear models (Fig. 5, top), which indicate the range within which the concentration of a new sample is expected to fall for a given concentration measured by the other method.

**Fig. 6.**
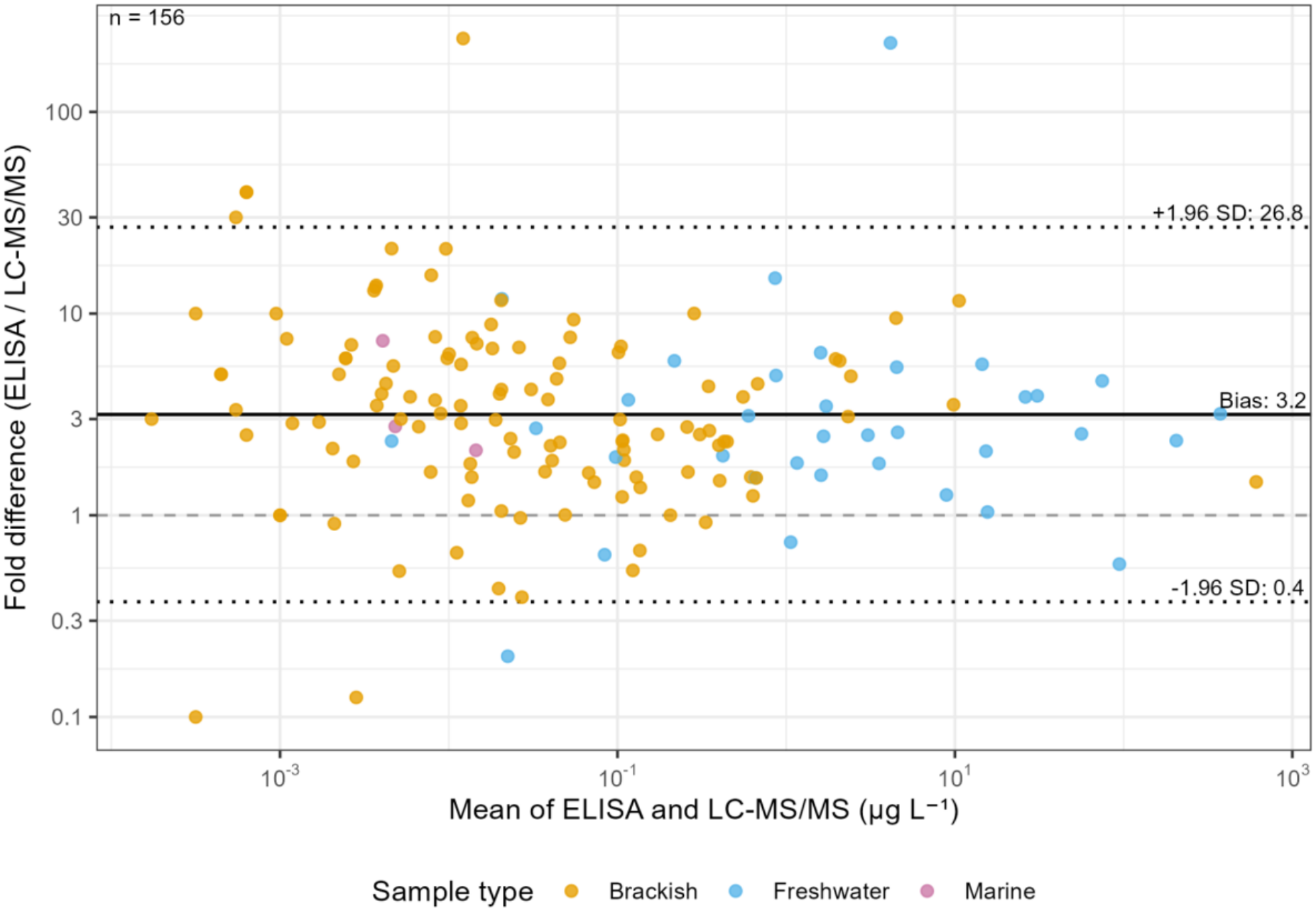
Bland-Altman plot of the agreement between ELISA and LC-MS/MS for microcystin/nodularin (MC/NOD), including only samples above the LOQ for both methods. The fold difference between methods (ELISA/LC-MS/MS) is plotted against the mean concentration of the two methods, both on a log_10_ scale. The dashed grey line indicates equality between the methods (fold difference = 1), the solid line the mean difference (bias), and the dotted lines the 95 % limits of agreement (bias ± 1.96 SD).

The PIs were wide. For example, at an ELISA concentration of 1 µg L^-1^, the predicted LC-MS/MS concentration was 0.30 µg L^-1^ (95% PI, 0.03–2.7 µg L^-1^). Thus, although the predicted concentration was consistent with the approximately threefold difference observed between the methods, the PI spanned nearly two orders of magnitude (i.e., almost 100-fold). Similarly, at a qPCR concentration of 10^6^ gc L^-1^, the predicted LC-MS/MS concentration was 0.15 µg L^-1^ (95% PI, 0.01–2.0 µg L^-1^), whereas the predicted ELISA concentration was 0.35 µg L^-1^ (95% PI, 0.02–5.1 µg L^-1^). These intervals spanned approximately 2.3 and 2.4 orders of magnitude, respectively, demonstrating substantial uncertainty in predicting an individual-sample concentration from the measurement obtained by the other method. Several sites were sampled repeatedly, which allowed the models (through a random effect of sampling site) to estimate how much the relationship between methods differed between sites. For LC-MS/MS versus ELISA, station differences were negligible (SD = 0.049 on the log_10_ scale, i.e. a factor of about 1.1). They were larger when the toxin methods were compared with qPCR: SD = 0.21 (factor 1.6) for LC-MS/MS and 0.27 (factor 1.9) for ELISA. Thus, the same number of *mcyE/ndaF* gene copies corresponded to higher toxin concentrations at some sites and lower at others. The ratios between methods (as log_10_ differences) for each site are shown in Supplementary Fig. S1.

For CYN, substantially fewer samples were detected for the different method pairs (n = 16, 16, and 45), and the concentrations covered a narrower range (Fig. 5, bottom). LC-MS/MS concentrations increased with both ELISA (slope 0.82, n = 16) and qPCR (slope 0.87, n = 16). In contrast, the relationship between ELISA and qPCR was weaker (slope 0.50, n = 45). Given the limited number of samples and the narrow concentration range, uncertainty estimates were not derived for these relationships, and no further analyzes were conducted.

## 4. Discussion

### 4.1 Emerging cyanotoxin risks in northern aquatic ecosystems

Filamentous cyanobacteria increasingly dominate summer surface waters in lakes and the Baltic Sea. Their documented northward expansion (Olofsson et al. 2020), westward spread (Karlson et al. 2025), and high abundance even in Arctic lakes (Lau et al. 2025) collectively indicate a rapidly changing cyanobacterial landscape driven by climate warming, declining salinity, eutrophication, and altered species distributions. Freshwater blooms frequently contain neurotoxins and other cyanotoxins at concentrations relevant for drinking- and recreational-water management (Dirks et al. 2024). Consequently, freshwater-brackish transition systems such as Lake Mälaren, the Stockholm archipelago, and rivers entering the Baltic Sea may act as corridors facilitating the spread of toxin-producing cyanobacteria into coastal ecosystems. This concern is supported by the widespread occurrence of toxin biosynthesis genes detected in the present study. The microcystin/nodularin marker *mcyE/ndaF* occurred in 90% of samples, while *cyrA* and *sxtA* were detected in 30% of samples. Such high frequencies demonstrate that the genetic potential for cyanotoxin production is broadly distributed across Swedish aquatic environments, including areas where toxin concentrations remain low. Together, these findings highlight the importance of toxin-focused monitoring programmes, complemented by knowledge of the distribution of toxin-producing cyanobacterial populations and the presence of toxin biosynthesis genes. Such complementary information improves our understanding of potential toxin production and raises awareness of the potential health risks associated with cyanobacterial populations carrying toxin biosynthesis genes, particularly in relation to drinking water safety.

### 4.2 Performance and complementarity of analytical approaches

#### 4.2.1 ELISA versus LC-MS/MS

Cyanotoxins comprise a chemically diverse group of compounds produced by numerous cyanobacterial taxa (Bouaïcha et al. 2019; Chorus and Welker 2021a). The ELISA assay detects microcystins and nodularins through the conserved ADDA moiety and therefore captures a broad range of congeners (Chorus and Welker 2021a). In contrast, LC-MS/MS quantifies only those congeners for which analytical standards are available. We observed a systematic method bias whereby ELISA concentrations were on average 3.2-fold higher than LC-MS/MS concentrations. This difference is likely attributable to the broader congener coverage of ELISA, although cross-reactivity with degradation products may also contribute, particularly during bloom senescence (Birbeck et al. 2019). Similar findings have been reported by Schürmann et al. (2024). Although thirteen microcystin congeners and nodularin-R were included in the LC-MS/MS method, numerous additional congeners are known to occur in nature (Bouaïcha et al. 2019). The distinction between methods becomes particularly interesting when the interpretation of the cyanotoxins measurements is complicated by the limited availability of regulatory guideline values. In the WHO guidelines for drinking water quality, a provisional guideline value is established only for microcystin-LR (1 µg L^-1^), reflecting the limited toxicological data available for other cyanotoxins (WHO 2020; 2022; Chorus and Walker 2021b). This limitation is also relevant when comparing analytical methods. As ELISA targets the ADDA moiety shared by many microcystins it can therefore provide an estimate of microcystin-related immunoreactivity beyond the specific congeners targeted by LC-MS/MS. In contrast, LC-MS/MS enables congener-specific identification and quantification but is generally limited to compounds included in the analytical method for which suitable reference standards are available. Consequently, ELISA may indicate a higher apparent microcystin burden than targeted LC-MS/MS, although differences in cross-reactivity and analytical coverage mean that the results are not directly interchangeable (U.S. EPA 2026).

#### 4.2.2 Chemical versus molecular methods

Our study represents one of the most extensive field-based evaluations of cyanotoxin monitoring approaches spanning multiple years, seasons, and aquatic environments. Previous studies have typically examined qPCR together with toxin measurements under laboratory conditions or with more limited field datasets (Madany et al. 2025; Schürmann et al. 2024). Consistent with studies from European lakes and rivers (Jablonska et al. 2024; Schürmann et al. 2024), strong agreement was observed between molecular and chemical methods. Madany et al. (2025) reported positive *mcyE* detections in 85.3-89.4% of cases when microcystin concentrations exceeded 0.3 µg L^-1^ based on LC-MS/MS or ELISA measurements. Similarly, Lu et al. (2020) demonstrated significant relationships between ELISA-derived microcystin concentrations and toxin-gene abundance. Whereas *mcyB* and *mcyG* have previously shown weak or absent relationships with measured microcystin concentrations (Li et al. 2026), the *mcyE/ndaF* marker applied here were largely proportional to both ELISA- and LC-MS/MS-derived toxin concentrations. These findings support the utility of *mcyE/ndaF* as a monitoring target for assessing hepatotoxin risk. The ability of qPCR to detect toxin-producing populations before toxins accumulate to concentrations of concern provides a potentially valuable early-warning tool. Based on the observed relationships, concentrations around 3 × 10^6^ *mcyE/ndaF* gene copies L^-1^ corresponded approximately to the drinking-water guideline value of 1 µg L^-1^ microcystins measured by ELISA. These concentrations are well above the measured LOQ, demonstrating that the qPCR assay is well suited to quantify levels that may be potentially hazardous. Similar gene-abundance thresholds have been proposed as management tools in previous studies (Schürmann et al. 2024).

### 4.3 Sources of variability among methods

Although strong overall agreement was observed among methods, discrepancies occurred for individual samples. Such variability likely reflects both methodological and ecological processes. Sampling remains one of the fundamental challenges in cyanotoxin monitoring. Bloom development, heterogeneous cell distributions (Rolff et al. 2007), intracellular versus extracellular toxin partitioning (U.S. EPA 2014), and interactions with suspended particles (Abbas et al. 2020) introduce substantial variability. Consequently, no sampling strategy can fully capture the spatial and temporal complexity of aquatic ecosystems. Differences between toxin-gene abundance and measured toxin concentrations may additionally arise because qPCR targets the biological potential for toxin production, whereas chemical methods quantify toxin molecules directly. Toxin-producing populations may be present without active toxin synthesis (Conduto António 2017), and toxins may persist even after producing populations have declined (Pinto et al. 2023). These inherent complexities emphasize the value of integrating multiple analytical approaches when evaluating cyanotoxin occurrence.

### 4.4 Environmental differences among freshwater, brackish and marine waters

The inclusion of freshwater, brackish Baltic Sea, and marine west-coast samples enabled evaluation of method performance across contrasting aquatic environments. Freshwater systems generally displayed the highest concentrations of cyanotoxins and toxin genes, consistent with previous surveys showing elevated cyanotoxin diversity and abundance in Swedish lakes (Dirks et al. 2024). In contrast, nodularin dominated many Baltic Sea samples, consistent with previous observations from the Baltic Sea region (Mazur-Marzec et al. 2012; Kumari et al. 2023). Some water samples from all three environments showed positive ELISA signals despite negative qPCR results, but they were usually very low so it can be that it was too close to the detection limit. In these samples, cyanobacteria were detected using 16S but the gene copy numbers were very low. The reverse was also observed but also then in samples with low copy numbers. Overall, environmental context remains a key factor when interpreting cyanotoxin monitoring data and selecting appropriate analytical approaches.

### 4.5 Beyond microcystins and nodularins: cylindrospermopsins and saxitoxins

Although microcystins remain the most frequently monitored cyanotoxins globally, the widespread occurrence of *sxtA* and *cyrA* in this study highlights the importance of considering additional toxin classes. Saxitoxin genes occurred frequently, particularly in freshwater environments. Saxitoxins are among the most potent cyanobacterial neurotoxins and have established guideline values for drinking water (Livsmedelsverket 2018). Similarly, Dirks et al. (2024) identified saxitoxins as an emerging concern in Swedish waters. It should be noted, however, that the qPCR assay employed here targets cyanobacterial saxitoxin producers and does not detect saxitoxin-producing dinoflagellates. Cylindrospermopsin genes were detected in both freshwater and brackish environments but were substantially less abundant in brackish waters. Despite the limited dataset, the observed agreement between ELISA measurements and *cyrA* gene abundance is consistent with previous findings linking cylindrospermopsin concentrations to biosynthesis-gene abundance (Zhang et al. 2014). Together, these findings suggest that monitoring programmes focused exclusively on microcystins may overlook other potentially relevant cyanotoxin hazards. From an analytical perspective, both cylindrospermopsins and saxitoxins differ considerably from microcystins and nodularins. Their high polarity and hydrophilic properties impose different requirements for sample preparation and chromatographic separation. Hydrophilic interaction liquid chromatography coupled with tandem mass spectrometry (HILIC-MS/MS) has proven suitable for analysing these compounds and has been successfully applied to saxitoxin profiling and related sample matrices (Dell’Aversano et al. 2005, D’Agostino et al. 2019, Thomas et al. 2024). In the present study, individual quantification of highly hydrophilic saxitoxin congeners was largely outside the analytical scope and should be addressed in future studies using dedicated analytical methods.

### 4.6 Intracellular and extracellular toxins: implications for drinking-water surveillance

The distribution of cyanotoxins between intracellular and extracellular compartments has important implications for both monitoring and water treatment. Microcystins and anatoxins are commonly associated with intact cyanobacterial cells, whereas cylindrospermopsin is frequently released into the surrounding water by living cells (U.S. EPA 2014). Consequently, analysis of cyanobacterial biomass alone may underestimate total toxin concentrations, particularly for cylindrospermopsin, for which a substantial proportion may occur in dissolved form (Boopathi and Ki 2014). In the present study, the proportion of toxin associated with biomass varied substantially among environments and individual samples. For MC/NOD, median biomass-associated toxin fractions were higher in freshwater samples than in brackish waters, although values ranged from nearly 0% to almost 100% across all environments. Such variability likely reflects differences in bloom stage, species composition, and environmental conditions. These patterns have direct implications for drinking-water treatment and surveillance. Conventional treatment approaches primarily target intact cyanobacterial cells, whereas dissolved toxins require additional removal processes. Furthermore, extracellular toxins may adsorb to suspended particles and dissolved organic matter, further complicating treatment procedures (Abbas et al. 2020). Therefore, monitoring programmes that focus solely on cellular toxin fractions may underestimate total cyanotoxin burdens and associated exposure risks in some systems.

### 4.7 Relative toxicity and interpretation of toxin-gene abundance

To evaluate the relative abundance of potentially toxic cyanobacteria, toxin-gene abundance was compared with cyanobacterial 16S gene abundance. Although ratios occasionally approached or exceeded one, such values should not be interpreted directly as toxic cells outnumbering cyanobacteria. Several biological factors complicate interpretation. Cyanobacteria are often polyploid and may possess multiple genome copies per cell. Conversely, 16S rRNA genes may occur in multiple copies per genome, with reported variation among taxa (Rinta-Kanto et al. 2005). In addition, amplification efficiencies and primer biases may differ among target genes. Consequently, toxin-gene:16S ratios are best regarded as relative indicators of toxic potential rather than direct estimates of toxic-cell proportions. Similar caveats have been highlighted previously for *Microcystis* populations and *mcy* genes (Rinta-Kanto et al. 2005). Nevertheless, the widespread occurrence of toxin genes relative to total cyanobacterial abundance underscores the broad distribution of potentially toxic populations across Swedish waters.

### 4.8 Implications for monitoring and management

The strong relationships observed among ELISA, LC-MS/MS, and qPCR support the implementation of integrated monitoring programmes. qPCR offers sensitive detection of toxin-producing populations and may function as an early-warning system, while ELISA provides rapid screening of total toxin burden. LC-MS/MS remains indispensable for toxin confirmation and congener-specific characterization. Although the quantification limit of the LC-MS/MS method in this study (0.1 µg L⁻¹) may be considered relatively high compared to biological assays and ELISA-based approaches, LC-MS/MS results revealed substantial toxin diversity, particularly in freshwater samples, indicating a high probability of toxin presence whenever cyanobacterial blooms occur. This finding highlights the value of congener-specific analyzes for characterizing cyanotoxin mixtures and assessing potential risks associated with bloom events. At present, regulatory frameworks for cyanotoxins in drinking water and food remain limited and the legally binding guideline value of 1 µg L⁻¹ for MC-LR is generally considered only when a risk of cyanobacterial blooms has been identified in a water source. Furthermore, most cyanotoxins are not included in a globally established system of toxic equivalency factors (TEF) for risk assessment following chemical analysis.

As a consequence, two samples containing the same total concentration of microcystins may differ substantially in actual toxicity depending on their congener composition. Consequently, LC-MS/MS becomes particularly valuable when the objective is to characterize specific toxins rather than toxin classes and would be indispensable should future regulatory limits or TEF-based risk assessment frameworks be established. From an analytical perspective, the lack of TEF values also means that the selection of the analytical method must be guided primarily by the study objective. Practical consequence for the choice of analytical approach therefore depends on whether the aim is broad screening for toxin presence or absence, congener-specific determination by LC-MS/MS, or exploring studies and risk awareness that seeks to account for both detected and potentially unknown but possibly present toxin congeners in the samples. Many monitoring methods have been developed around a limited number of well-characterized cyanotoxins. If certain congeners exhibit higher toxic potency than the reference compounds on which these methods are based, targeted analytical approaches may fail to capture part of the true toxicological burden, thereby increasing the risk of underestimating toxicity. This concern is particularly relevant for congeners such as MC-LF and MC-LW, which have demonstrated higher cellular toxicity than MC-LR according to some studies (Fotler and Dietrich 2025).

## 5. Conclusions

This study represents one of the most extensive field-based comparisons of ELISA, LC-MS/MS, and qPCR for cyanotoxin monitoring across freshwater, brackish, and marine environments. A major strength of the study is its large scale, encompassing more than 800 samples collected across multiple years, seasons, and aquatic environments, providing a broad assessment of cyanotoxin occurrence and monitoring performance across Swedish waters. The widespread occurrence of *mcyE/ndaF*, *cyrA*, and *sxtA* genes demonstrates that the genetic potential for cyanotoxin production is broadly distributed, highlighting the need for continued surveillance of both established and emerging cyanotoxin threats.

Despite methodological differences, ELISA, LC-MS/MS, and qPCR showed strong overall agreement and provided complementary information. ELISA offered sensitive screening of total cyanotoxin burden, LC-MS/MS enabled specific identification and quantification of toxin congeners, and qPCR provided highly sensitive detection of toxin-producing populations and early-warning capability. No single method captured all aspects of cyanotoxin risk, supporting the implementation of integrated monitoring strategies that combine molecular and chemical approaches to improve cyanotoxin detection, risk assessment, and management.

Field sampling will never be able to fully capture the spatial and temporal variability of cyanobacterial blooms, molecular assay performance depends on primer selection and gene targets, and LC-MS/MS analyzes are constrained by the availability of analytical standards for toxin congeners. Nevertheless, the consistent patterns observed among methods across a large environmental gradient support the robustness of the conclusions. Combined monitoring approaches are likely to become increasingly important as cyanobacterial blooms expand under environmental change, and as future regulatory frameworks potentially move beyond single-toxin monitoring toward more comprehensive assessments of cyanotoxin occurrence and cumulative toxicity.

## Supporting information

Supplementary Material Olofsson et al.

## Acknowledgements

The project was funded by the Board of Agriculture and European Union (nr. 2022-4385) and the Swedish Agency for Marine and Water and Management. This work is partly a result of a collaboration with a project funded by the Swedish Research Council Formas (nr. 2022-02117). We want to thank Joel Segersten from SLU for water collection, local municipalities for sending lake samples, SMHI for sampling in the Baltic Proper, and Umeå Marine Sciences Center for samples from the coastal Gulf of Bothnia. We also thank Fanny Persson for providing expertise in qPCR and support for the LOD/LOQ detection assays and to Claudia von Brömssen for statistical advice.

## Author contributions

MO - Conceptualization, Methodology, Investigation, Resources, Visualization, Funding acquisition, Writing - original draft, Project administration. AC - Methodology, Investigation, Data curation, Visualization, Formal analysis, Writing - original draft. SP - Validation, Data curation, Formal analysis, Visualization, Writing - original draft. AA - Methodology, Investigation, Validation, Writing - review and editing. LD - Methodology, Investigation, Validation, Writing - review and editing. BK - Conceptualization, Investigation, Resources, Writing - review and editing, Funding acquisition. AZM - Conceptualization, Methodology, Validation, Investigation, Resources, Writing - original draft, Funding acquisition.

