## Supplementary Material Olofsson et al. for "Advancing Cyanobacterial Toxin Monitoring Capacity: A Large-Scale Multi-Year Comparison of ELISA, LC-MS/MS, and qPCR in Temperate Waters"

*Corresponding Authors: Malin.olofsson@slu.se , Aida.zuberovicmuratovic@slv.se



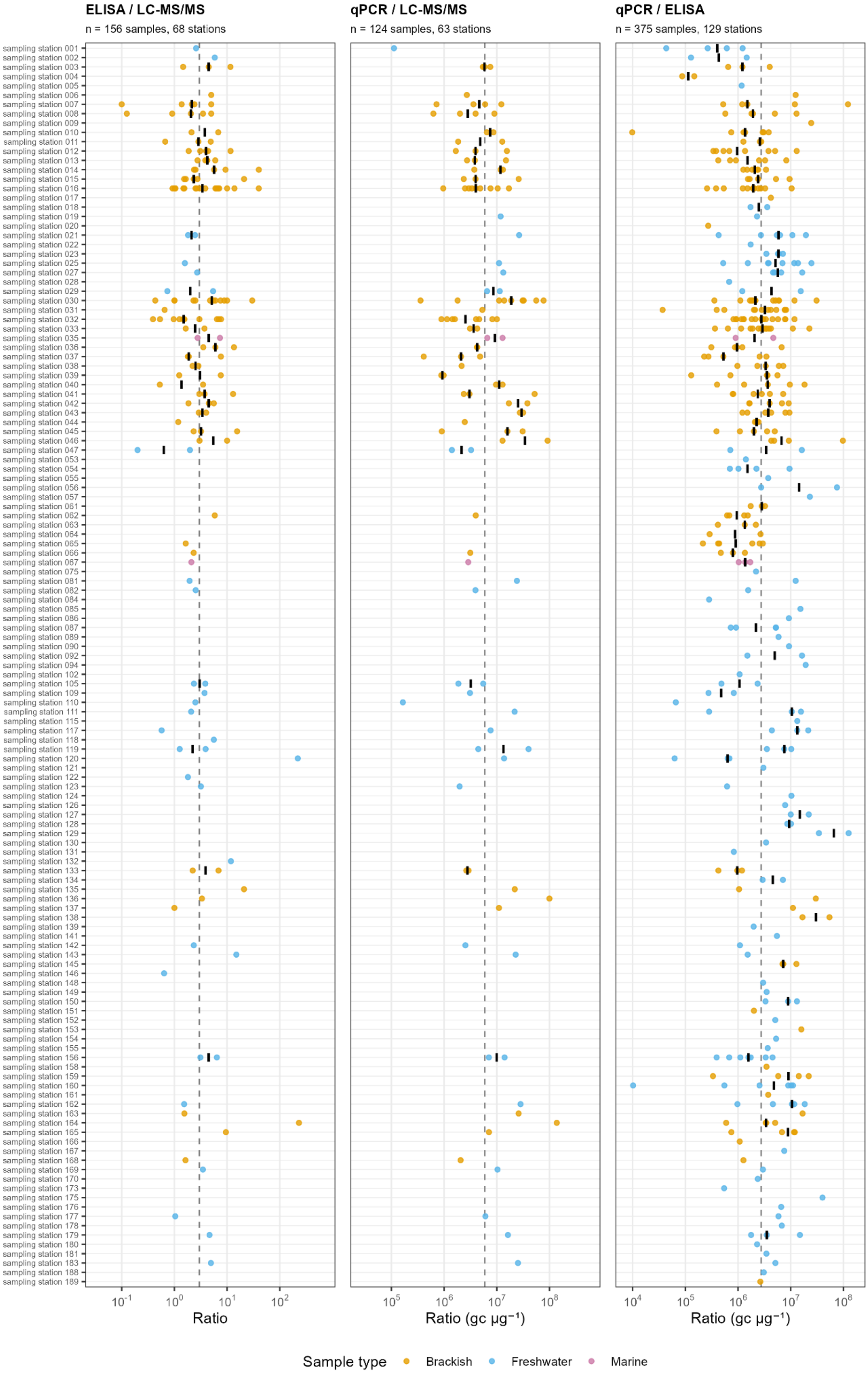


**Fig. S1.** Ratios between methods for microcystin/nodularin (MC/NOD) per sampling site. Left: ELISA / LC-MS/MS. Middle: qPCR / LC-MS/MS. Right: qPCR / ELISA. Each point is one sample, coloured by sample type. Black horizontal bars show the station median for stations with at least two samples, and the dashed line shows the median across all samples.
